# A histopathological resource of age-associated multiorgan lesions in *Cracd*-deficient mice

**DOI:** 10.64898/2026.12.08.772328

**Authors:** Yoojeong Seo, Jie Zhang, Sohee Jun, Jae-Il Park

## Abstract

CRACD (Capping Protein Inhibiting Regulator of Actin Dynamics) regulates actin cytoskeletal dynamics and has been implicated in cellular differentiation, heterogeneity, and plasticity. Previous studies have demonstrated that CRACD deficiency promotes aberrant differentiation and neuroendocrine (NE)-associated phenotypes in distinct cancer models. However, whether similar pathological features spontaneously emerge during aging in the absence of additional engineered oncogenic mutations remains unclear. Here, we characterized age-associated pathological abnormalities in *Cracd*-deficient mice. Aged *Cracd* heterozygous and homozygous knockout (KO) mice exhibited diverse lesions involving multiple organs, including the liver, pancreas, kidney, spleen, and reproductive tract. Histopathological and immunohistochemical analyses revealed heterogeneous tissue alterations, with nuclear Ascl1 expression in selected lesions indicating NE-associated characteristics. Furthermore, liver specimens displayed distinct morphological abnormalities, including steatosis-like changes and variable collagen deposition, suggesting heterogeneous hepatic remodeling. Together, these findings demonstrate that pathological features associated with aberrant differentiation can arise spontaneously in aged *Cracd*-deficient mice without additional engineered oncogenic mutations. This study provides a histopathological resource that extends our previous observations of CRACD-associated cellular plasticity and highlights the potential importance of CRACD in maintaining tissue homeostasis during aging.

## Introduction

Cellular differentiation and plasticity are fundamental processes that maintain tissue homeostasis and enable cellular adaptation to physiological and pathological conditions ^1^. During aging, progressive alterations in cellular identity, tissue architecture, and regenerative capacity can disrupt tissue homeostasis and contribute to the development of hyperplastic and neoplastic lesions ^2, 3^. Although genetic alterations in oncogenic signaling pathways are major drivers of tumorigenesis, dysregulation of cytoskeletal organization and cell fate regulatory mechanisms can also influence cellular differentiation and phenotypic heterogeneity ^4^. Understanding how these processes contribute to age-associated pathological changes is therefore important for elucidating the mechanisms underlying tissue dysfunction and tumor development.

The actin cytoskeleton plays a critical role in regulating cell morphology, polarity, differentiation, and intracellular signaling. CRACD is an actin-capping protein inhibitor that regulates actin filament dynamics by antagonizing actin-capping proteins (CapZA/B) ^5^. The implication of CRACD, initially known as KIAA1211/CRAD, as a tumor suppressor was first introduced by the exome sequencing of small cell lung cancer (SCLC) patients ^6, 7^. Later, CRACD was found to be frequently mutated or downregulated in many cancers ^5^. Our previous studies have demonstrated that CRACD deficiency disrupts actin cytoskeletal organization and is associated with abnormal tissue differentiation and tumor-associated phenotypes in multiple organs ^5, 8–10^. CRACD loss has been implicated in the emergence of NE-associated cellular states, increased intratumoral heterogeneity, and enhanced cellular plasticity in experimental cancer models ^8, 9^. These findings suggest that CRACD contributes not only to cytoskeletal regulation but also to the maintenance of cellular identity and differentiation states.

Despite these advances, the long-term pathological consequences of CRACD deficiency in the absence of additional engineered oncogenic mutations remain unclear. Previous studies have primarily investigated CRACD-associated phenotypes in defined experimental settings, including models containing additional oncogenic alterations. Whether CRACD deficiency alone is associated with the spontaneous emergence of similar differentiation-associated pathological features during aging remains an important unanswered question. Moreover, the spectrum of multiorgan lesions and their histopathological characteristics in aged *Cracd*-deficient mice has not been systematically documented.

Here, we characterized spontaneous multiorgan pathological abnormalities in aged *Cracd* heterozygous and homozygous KO mice without additional engineered oncogenic mutations. Gross pathological examination and histological analyses revealed diverse lesions involving the liver, pancreas, kidney, spleen, and reproductive tract. Notably, selected lesions exhibited nuclear expression of the NE-associated transcription factor Ascl1, suggesting the emergence of NE-associated differentiation features. In addition, liver specimens displayed heterogeneous morphological alterations, including steatosis-like changes and variable collagen deposition. Together, these observations provide a histopathological resource documenting the long-term pathological features of CRACD deficiency and extend previous findings linking CRACD dysregulation to aberrant cellular differentiation and plasticity into the context of aging.

## Materials and methods

### Mice and tissue collection

*Cracd*-deficient C57BL/6 mice were maintained at the MD Anderson Division of Laboratory Animal Resources under specific pathogen-free conditions, with a 12-h light/dark cycle and ad libitum access to food and water. Mice were monitored every day and euthanized at the indicated ages or when they met institutional criteria for humane endpoints. At necropsy, tissues were collected, photographed, and fixed in 10% neutral-buffered formalin before paraffin embedding. The cohort included 7 *Cracd*^+/−^ mice (5 males and 2 females) and 5 *Cracd*^−/−^ mice (3 males and 2 females). No statistical comparisons were performed for the descriptive analysis of age-associated lesions. All animal procedures were approved by the Institutional Animal Care and Use Committee of The University of Texas MD Anderson Cancer Center (protocol no. 00001140) and performed in accordance with institutional guidelines.

### Histology and immunohistochemistry

Formalin-fixed, paraffin-embedded tissue sections were deparaffinized and rehydrated. Antigen retrieval was performed using citrate buffer (Vector, H-3300) or Tris-based buffer (Vector, H-3301). Endogenous peroxidase activity was blocked by incubating the sections in 3% hydrogen peroxide solution (Fisher Scientific, S25359A) for 1 h. Sections were then incubated with primary antibodies against chromogranin A (Chga; 1:5,000; Abcam, ab15160), Ascl1 (1:5,000; Abcam, ab211327), Ki67 (1:200; Abcam, ab16667), or cleaved caspase-3 (CC3; 1:100; Cell Signaling Technology, 9579) for overnight at 4°C. HRP-conjugated secondary antibody (Vector Laboratories, MP-7451-15) was used for detection, and immunoreactivity was visualized using ImmPACT DAB (Vector Laboratories, SK-4105). Nuclei were counterstained with Hematoxylin QS (Vector Laboratories, H-3301-250). Images were captured using ECHO Revolve (ECHO) microscope.

### Sirius Red staining

Paraffin-embedded tissue sections were deparaffinized and rehydrated. Sirius Red staining was performed using a Picrosirius Red Stain Kit (Abcam, ab150681) according to the manufacturer’s instructions. Stained sections were imaged using ECHO Revolve (ECHO) microscope.

## Results

### Spontaneous multiorgan pathological lesions in aged *Cracd*-deficient mice (Figure 1)

Previous studies have demonstrated that CRACD deficiency is associated with diverse pathological phenotypes, including intestinal and pulmonary hyperplasia, pancreatic intraductal papillary mucinous neoplasms (IPMNs), and aberrant cellular differentiation ^5, 8–10^. CRACD loss has been linked to NE-associated differentiation and cellular plasticity in experimental cancer models. These observations prompted us to investigate whether similar pathological characteristics could emerge spontaneously in aged *Cracd*-deficient mice without additional engineered oncogenic mutations (Fig. 1A).

**Figure 1.**
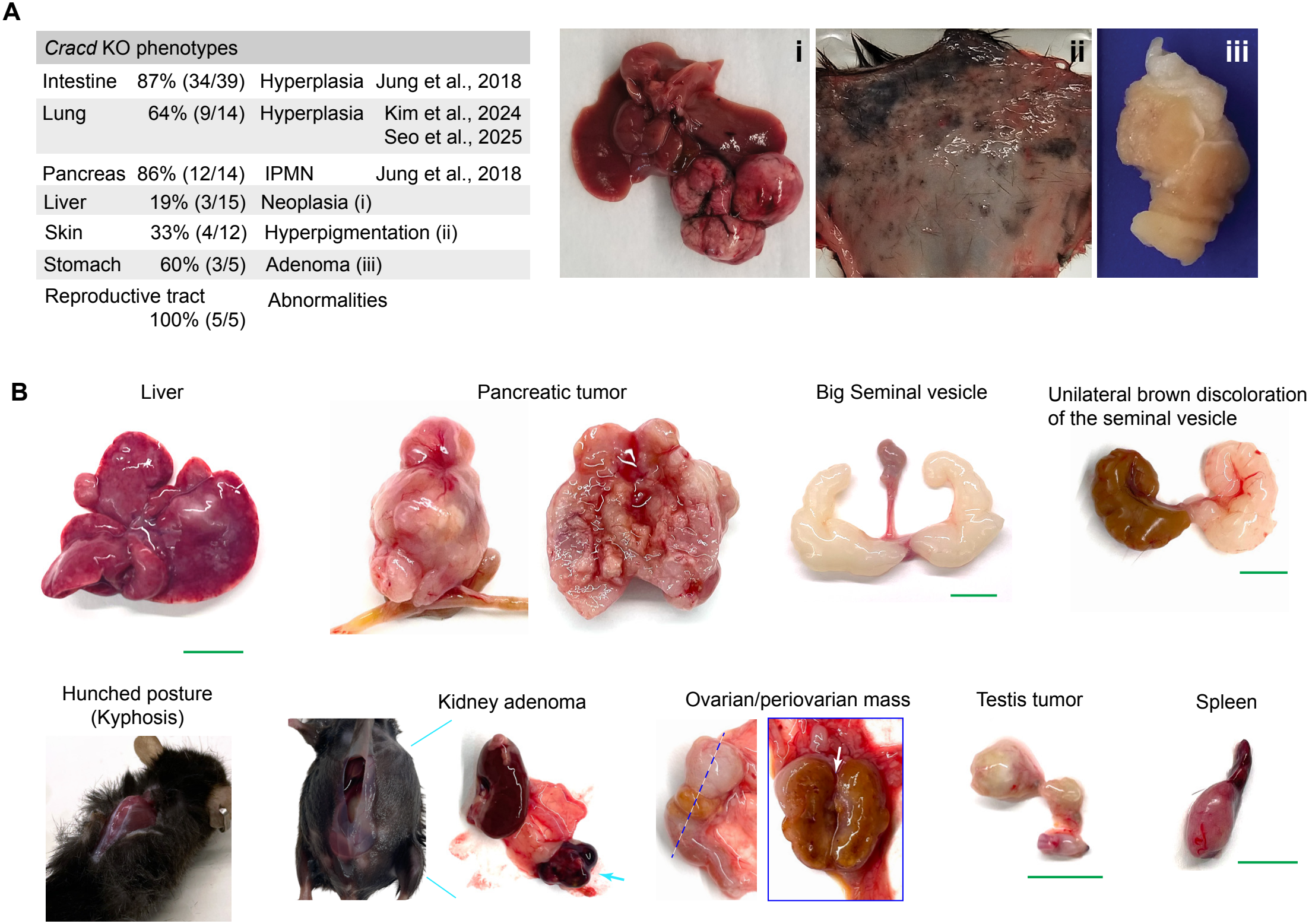
Age-associated multiorgan pathological abnormalities. **(A)** Summary of previously reported pathological phenotypes associated with CRACD deficiency, including intestinal and pulmonary hyperplasia, pancreatic intraductal papillary mucinous neoplasms (IPMNs), hepatic neoplasia, skin hyperpigmentation, gastric adenoma, and reproductive tract abnormalities. Representative gross images show (i) hepatic neoplasia, (ii) skin hyperpigmentation, and (iii) gastric adenoma. **(B)** Representative gross pathological images of aged *Cracd*-deficient mice showing abnormalities involving multiple organs, including hepatic masses, pancreatic lesions, enlargement and unilateral brown discoloration of the seminal vesicles, a kidney-associated mass, a suspected ovarian or peri-ovarian mass, a testicular mass, and splenic abnormalities. Additional findings include a hunched posture (kyphosis) and a firm mass with a yellow-brown cut surface of undetermined tissue origin. Blue arrows indicate the tumor-like masses. The number of mice with recorded abnormalities in each organ is summarized in Table 1. Scale bars, 1 cm.

**Table 1.** Age and observed abnormalities in aged *Cracd*-deficient mice. Data are shown for individual mice. The cohort included 7 *Cracd*^+/−^ mice (5 males and 2 females) and 5 *Cracd*^−/−^ mice (3 males and 2 females).

To characterize the long-term pathological consequences of CRACD deficiency, we examined gross abnormalities in aged *Cracd* heterozygous (*Cracd*^+/-^) and homozygous KO (*Cracd*^-/-^) mice. Our pathological records included 12 animals aged 25.4-33.1 months, comprising seven heterozygous and five homozygous KO mice (Table 1). Gross abnormalities were recorded in all 12 mice. The most frequently affected sites were the reproductive tract (9/12, 75%) and liver (8/12, 67%), followed by the pancreas (4/12, 33%), spleen (3/12, 25%), and kidney (2/12, 17%) (Table 2; Fig. 1B). Individual mice could have abnormalities involving multiple organs; therefore, these organ-specific counts are not mutually exclusive. Representative findings included hepatic nodules or masses, pancreatic lesions, renal abnormalities, splenic abnormalities, and enlargement or discoloration of the seminal vesicles. Kyphosis, ascites, and gastrointestinal bleeding were also recorded in individual mice.

**Table 2.** Organ-specific frequency of gross abnormalities in aged *Cracd*-deficient mice. Values are shown as the number of mice with a recorded abnormality in each organ over the total number examined for each genotype (n/N, %).

Notably, several mice exhibited pathological abnormalities affecting more than one organ, suggesting a broad spectrum of tissue alterations associated with long-term CRACD deficiency. These findings document the spontaneous occurrence of multiorgan pathological lesions in aged *Cracd*-deficient mice, providing an opportunity to investigate whether these lesions exhibit differentiation-associated features resembling those previously identified in CRACD-deficient cancer models.

### NE-associated characteristics of spontaneous lesions in *Cracd* KO mice (Figure 2)

Given our previous findings linking CRACD deficiency to NE differentiation and cellular plasticity, we next investigated whether spontaneous lesions arising in aged *Cracd*-deficient mice exhibited similar histopathological characteristics. Representative lesions from the liver, pancreas, spleen, kidney, and reproductive tract were examined by hematoxylin and eosin (H&E) staining and immunohistochemical analyses (Fig. 2). Histological examination revealed heterogeneous tissue architecture and cellular morphology among the affected organs.

**Figure 2.**
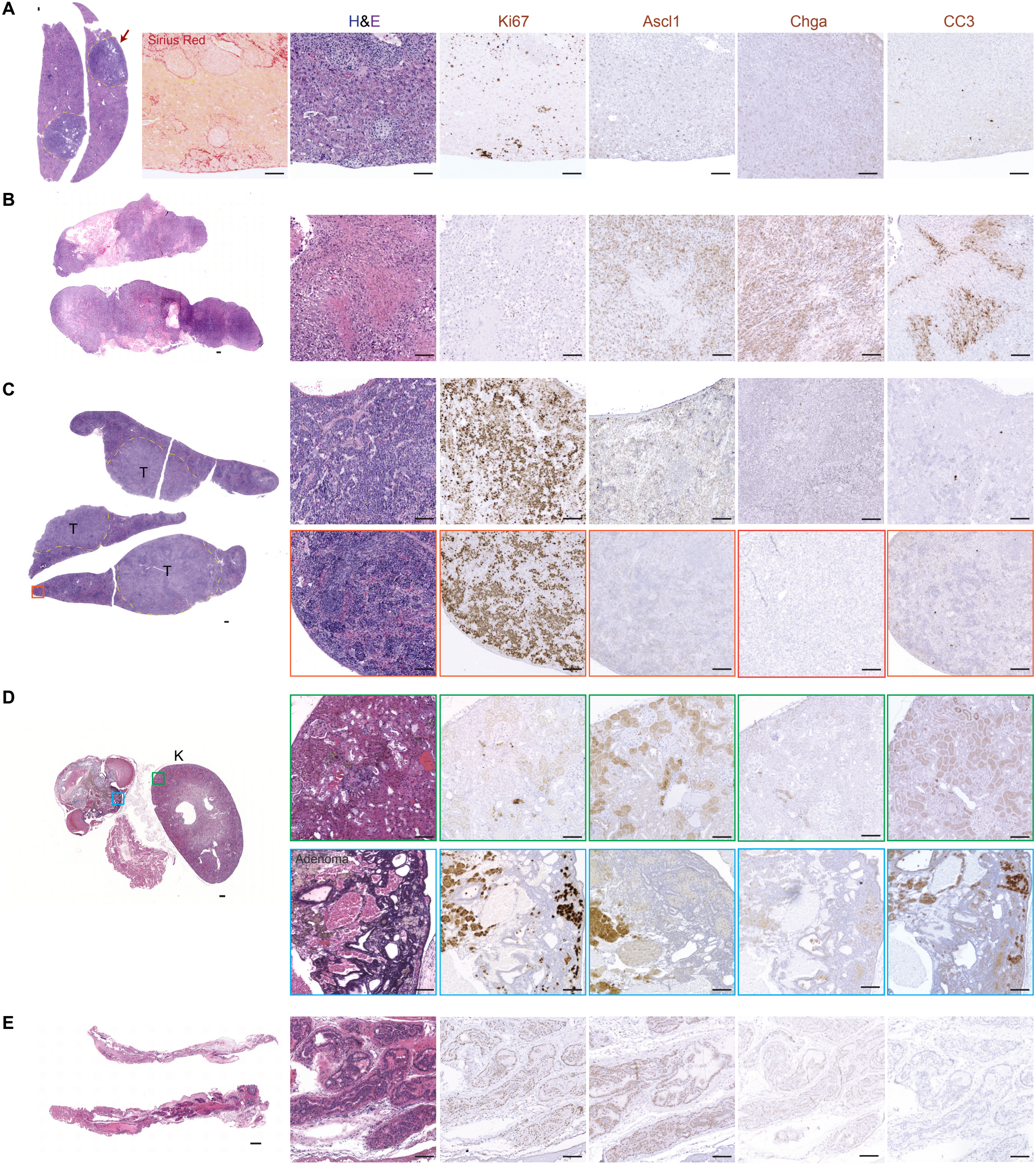
Histopathological characterization and neuroendocrine-associated features of multiorgan lesions. **(A)** Representative whole-tissue section and higher-magnification images of a hepatic lesion stained with H&E, Sirius Red, and immunohistochemical markers, including Ki67, Ascl1, Chga, and CC3. The dashed outline indicates the abnormal region. Scale bars: 500 µm (left), 50 µm. **(B)** Representative H&E and immunohistochemical images of a pancreatic lesion showing staining for Ki67, Ascl1, Chga, and CC3. Scale bars: 500 µm (left), 50 µm. **(C)** Representative whole-tissue sections and higher-magnification images of splenic lesions stained with H&E, Ki67, Ascl1, Chga, and CC3. Dashed outlines indicate the regions of abnormal tissue, and T denotes the tumor-associated regions. Scale bars: 500 µm (left), 50 µm. **(D)** Histopathological characterization of a kidney-associated mass and adjacent renal tissue using H&E and immunohistochemical staining for Ki67, Ascl1, Chga, and CC3. K indicates the kidney. The upper and lower rows show representative regions of renal tissue and the associated lesion, respectively. Scale bars: 500 µm (left), 50 µm. **(E)** Representative H&E and immunohistochemical images of a seminal vesicle exhibiting unilateral brown discoloration, including staining for Ki67, Ascl1, Chga, and CC3. Scale bars: 500 µm (left), 50 µm. Representative images from > 3 mice per genotype.

In the liver, macroscopic examination showed multi-nodular, expansile masses compressing the adjacent uninvolved hepatic parenchyma (Fig. 1A, 1B, 2A). H&E staining displayed complete effacement of normal hepatic cord architecture by densely packed hypercellular sheets composed of atypical cells with hyperchromatic nuclei and elevated nuclear-to-cytoplasmic (NC) ratios (Fig. 2A). Sirius Red staining highlighted prominent pericellular and septal collagen deposition, indicating tumor-associated desmoplasia (Fig. 2A). Immunohistochemistry (IHC) showed focal, patchy nuclear Ki67 positivity along with Ascl1 and Chga expression and barely detectable cleaved caspase-3 (CC3) signal (Fig. 2A).

In the pancreas, aged *Cracd* KO mice developed large, firm, lobulated tan-pink masses (Fig. 1B). Histologically, these lesions exhibited classic features of pancreatic NE tumors (PNETs), arranged in ribbons, trabeculae, and solid nests of uniform round-to-ovoid cells with scant cytosplasm, and high NC ratios, separated by hyalinized fibrovascular stroma (Fig. 2B). Consistent with NE lineage commitment, tumor cells displayed diffuse, moderate-to-strong Ascl1 immunoreactivity throughout the neoplastic sheets accompanied by Chga expression (Fig. 2B). These PNETs exhibited low-to-moderate nuclear Ki67 signal, while CC3 reactivity was restricted to band-like zones (Fig. 2B).

In the spleen, *Cracd* KO mice presented with marked splenomegaly distorted by multiple large tumor nodules (T) (Fig. 1B, 2C). H&E sections revealed dense, diffuse sheets of small-to-medium hyperchromatic cells with markedly increased NC ratios (Fig. 2C). Notably, splenic tumors exhibited prominent nuclear Ki67 signals (Fig. 2C). Weak and focal Ascl1 staining was detectable, but CC3-positive apoptotic cells were sparse (Fig. 2C).

The kidney from *Cracd* KO mice showed well-demarcated, dark subcapsular cortical nodules adjacent to normal renal parenchyma (K) (Fig. 1B, 2D). Histopathological examination exhibited a tubulopapillary and cystic renal adenoma lined by stratified cuboidal-to-columnar epithelial cells with hyperchromatic nuclei and elevated NC ratios (Fig. 2D). IHC staining indicated clustered Ki67 positivity within solid and papillary epithelial nests (Fig. 2D). Additionally, distinct clusters of neoplastic cells within the adenoma displayed intense Ascl1 staining, suggesting focal NE-associated differentiation, whereas CC3 signal was limited to tubular cells and intraluminal cellular debris (Fig. 2D).

The male reproductive tract of *Cracd* heterozygous KO mice frequently exhibited unilateral brownish-amber discoloration and distention of the seminal vesicle, contrasting with the normal pale contralateral horn (Fig. 1B, 2E). H&E staining showed dilated glandular lumens lined by papillary epithelial hyperplasia and increased NC ratios (Fig. 2E). The hyperplastic epithelium showed clear and strong expression of nuclear Ki67 as well as Ascl1, while CC3-positive cells were rare (Fig. 2E).

In addition to Ascl1, Chga, another NE marker, was detectable in selected lesions from aged *Cracd* KO organs (Fig. 2A-E). The expression of such NE markers is particularly relevant to our previous studies demonstrating that CRACD deficiency is associated with NE differentiation and altered cellular states in distinct cancer models. Although Ascl1 and Chga expression do not establish a definitive NE tumor diagnosis, their presence in spontaneously arising lesions suggests that NE-associated differentiation features can emerge in aged *Cracd*-deficient mice without additional engineered oncogenic mutations.

### Heterogeneous hepatic alterations and steatosis-like features (Figure 3)

In addition to the multiorgan lesions described above, gross examination frequently identified hepatic abnormalities in aged *Cracd*-deficient mice. To further characterize these alterations, we examined four representative liver specimens using H&E and Sirius Red staining (Fig. 3).

**Figure 3.**
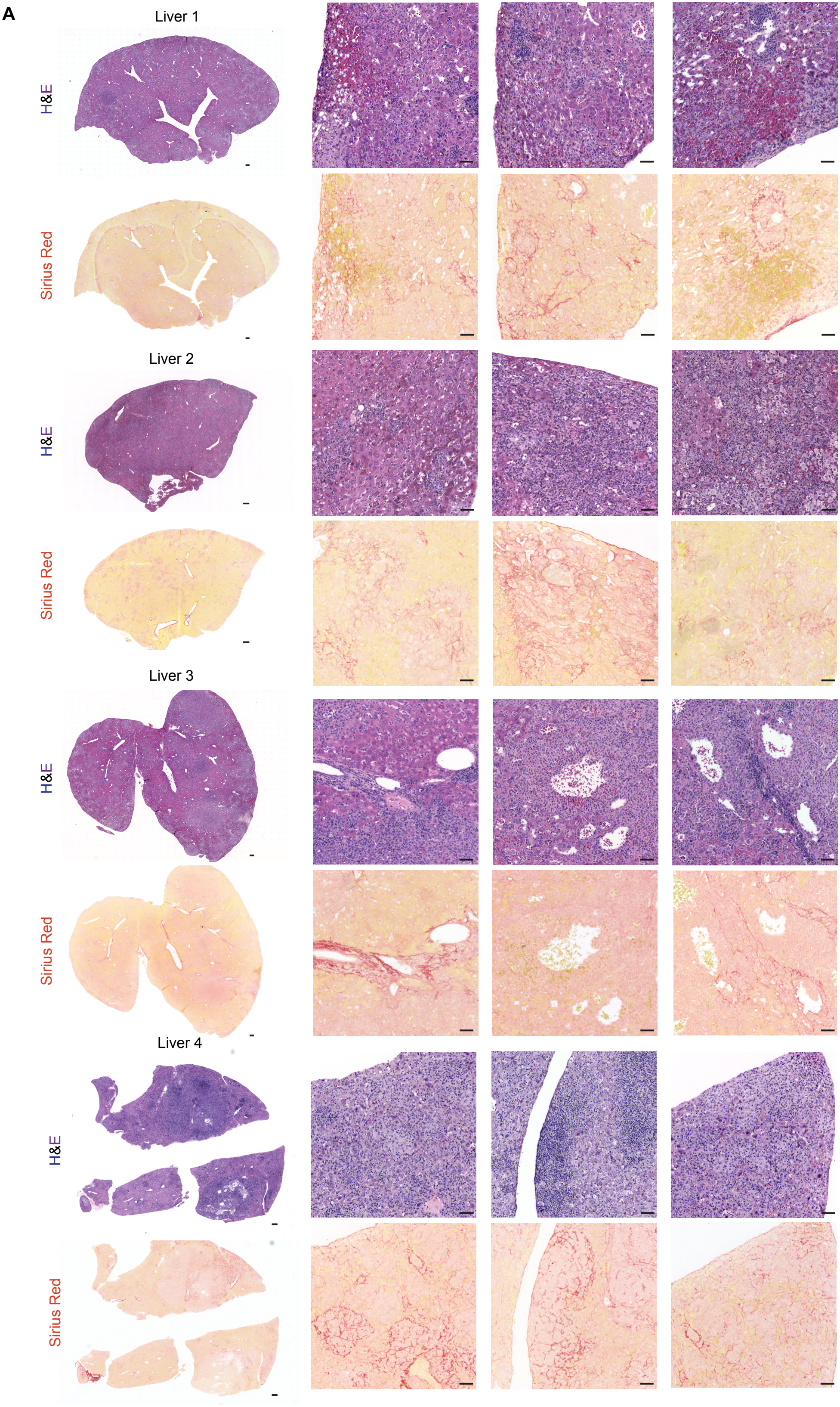
Heterogeneous hepatic histopathological alterations and collagen deposition. **(A)** Representative whole-tissue sections and higher-magnification images of four liver specimens (Liver 1-4) from aged *Cracd*-deficient mice stained with H&E and Sirius Red. Scale bars: 500 µm (left), 50 µm.

Histological examination revealed heterogeneous hepatic architectural changes, including morphological abnormalities suggestive of steatosis in selected regions. The extent and distribution of these alterations varied among individual liver specimens. Sirius Red staining further revealed variable patterns of collagen deposition, indicating heterogeneity in extracellular matrix remodeling and fibrosis-associated histological features.

These observations suggest that the pathological consequences associated with long-term CRACD deficiency may extend beyond focal neoplastic lesions to include broader alterations in hepatic tissue architecture. Although additional analyses are required to establish the extent of lipid accumulation and fibrosis and their relationship to CRACD deficiency, these findings document a spectrum of hepatic pathological changes in aged *Cracd*-deficient mice.

Collectively, our analyses reveal diverse spontaneous pathological abnormalities in aged *Cracd*-deficient mice, including multiorgan lesions with NE-associated features and heterogeneous hepatic remodeling. These findings provide a histopathological resource for investigating the long-term consequences of CRACD deficiency and their potential relationship to cellular differentiation, heterogeneity, and tissue homeostasis during aging.

## Discussion

This study provides a histopathological characterization of age-associated multiorgan lesions in *Cracd*-deficient mice, highlighting NE-associated features and heterogeneous hepatic alterations. An important aspect of these findings is that such pathological phenotypes were observed in mice carrying germline *Cracd* alterations without additional engineered oncogenic mutations. Although previous studies have established a role for CRACD deficiency in aberrant differentiation, NE plasticity, and tumor heterogeneity in experimental cancer models ^5, 8–10^, the present observations suggest that related pathological characteristics may also emerge spontaneously over prolonged aging. These findings raise the possibility that CRACD deficiency creates a tissue context permissive for progressive alterations in cellular identity and homeostasis.

As a regulator of actin filament dynamics, CRACD may influence cell fate decisions through cytoskeleton-dependent signaling pathways. Previous studies have demonstrated that CRACD loss disrupts actin organization and alters signaling networks involved in cellular differentiation, including WNT/β-catenin ^5^, YAP, and NOTCH pathways ^9^. Suppression of YAP1-NOTCH signaling following CRACD depletion has been linked to the induction of ASCL1-associated NE programs in lung cancer models ^9^. These findings provide a potential mechanistic framework for interpreting the NE-associated characteristics observed in the aged *Cracd*-deficient mice.

Prolonged dysregulation of actin-dependent signaling may progressively alter the stability of differentiated cellular states, potentially facilitating the emergence of aberrant lineage-associated phenotypes. However, the activity of these pathways was not directly examined in the present lesions, and their contributions may differ among organs and cellular contexts. Furthermore, in addition to such signaling pathways, CRACD loss might directly control gene transcription through dysregulating nuclear actin homeostasis ^4, 9^.

The cellular origin of the ASCL1-positive lesions represents another important question. NE-associated features may arise through the expansion of pre-existing NE or progenitor-like cell populations, or through altered differentiation of resident non-NE epithelial cells. Recent studies have demonstrated that differentiated epithelial cells retain substantial lineage plasticity during tissue regeneration. For example, Kim et al. (2024) ^8^ showed that the PCLAF-DREAM transcriptional axis regulates alveolar type 2 cell plasticity and differentiation toward alveolar type 1 cells during lung regeneration. Although this process does not directly establish the origin of NE cells, it illustrates how changes in transcriptional regulation can modify epithelial cell identity in adult tissues. In this context, the NE-associated features observed in aged *Cracd*-deficient mice may reflect altered lineage maintenance or differentiation programs. Nevertheless, whether these lesions originate from pre-existing NE cells, tissue-resident progenitors, or differentiated epithelial cells undergoing lineage reprogramming remains unresolved and will require lineage-tracing approaches.

In addition to NE-associated alterations, aged *Cracd*-deficient mice exhibited heterogeneous hepatic abnormalities, including steatosis-like morphological changes and variable collagen deposition. Although hepatic lipid accumulation and fibrotic remodeling can accompany aging, their development is influenced by genetic background, metabolic conditions, and environmental factors and is not an inevitable consequence of chronological aging. The hepatic phenotypes observed here may therefore reflect interactions between prolonged CRACD deficiency and age-associated changes in tissue homeostasis. Given the involvement of actin cytoskeletal dynamics and YAP signaling in hepatic tissue organization and remodeling, altered cytoskeletal regulation represents a plausible mechanism contributing to these abnormalities. However, the present findings do not establish a direct relationship between CRACD deficiency and hepatic lipid metabolism or fibrosis.

Several limitations should be considered when interpreting these findings. Because *Cracd* alterations were present in the germline, the observed phenotypes may reflect cumulative effects of CRACD deficiency during development, tissue maintenance, and aging rather than changes arising exclusively in adulthood. Therefore, conditional *Cracd* KO models, such as floxed alleles for Cre-mediated KO, will help determine the effects of CRACD deficiency in a spatiotemporal manner. Furthermore, characterization of these phenotypes requires long-term maintenance of genetically modified mice, which presents practical challenges and limits the availability of sufficiently large, age-matched cohorts. The small cohort size and limited number of female mice precluded robust statistical comparisons of lesion incidence between genotypes and assessment of sex-specific differences. In addition, because the mice were examined at different ages and primarily at necropsy, the timing and progression of individual lesions could not be determined. Nevertheless, these observations provide a valuable histopathological resource that complements previous mechanistic studies of CRACD-associated cellular plasticity. Moreover, it has been consistently observed that Cracd heterozygotes (+/-) exhibit more severe phenotypes in cell hyperplasia and plasticity than homozygous (-/-) KOs, warranting further study. A possible explanation is that homozygous KO may be too stressful for cells to adapt and develop phenotypes, whereas heterozygotes experience permissive dysfunction.

Together, by documenting NE-associated and hepatic pathological features in aged *Cracd*-deficient mice, this study provides a foundation for future investigations into the long-term roles of CRACD in cellular differentiation, tissue homeostasis, and age-associated disease.

## Author contributions

Conceptualization: Y.S., J.-I.P.

Methodology: Y.S., J.-I.P.

Investigation: Y.S., J.Z., S.J., J.-I.P.

Software: Y.S.

Data analysis: Y.S., J.-I.P.

Data curation: Y.S.

Writing - original draft: Y.S.

Writing - review and editing: Y.S., J.-I.P.

Visualization: Y.S.

Supervision: J.-I.P.

Project administration: J.-I.P.

Funding acquisition: Y.S., J.-I.P.

## Acknowledgments

This work was supported by the Cancer Prevention and Research Institute of Texas (RP200315 to J.-I.P.), the National Cancer Institute (CA278967, CA278971, and CA279867 to J.-I.P.), and the American Association for Cancer Research (25-40-60-SEO to Y. S.).

